# Computational Characterization of Protein–Protein Interactions across Diverse Cell–Cell Interfaces

**DOI:** 10.64898/2026.12.10.772902

**Authors:** Drew Jones, Zhaoqian Su, Yinghao Wu

## Abstract

Cell–cell communication is fundamental to tissue organization, immune regulation, and development, yet how diverse cell adhesion molecules (CAMs) collectively organize into functional interaction networks at distinct cell–cell interfaces remains poorly understood. Here, we present an integrative computational framework that combines curated intercellular interaction databases, cell-type–specific expression profiles, network analysis, and structural modeling to systematically dissect CAM-mediated protein–protein interactions (PPIs) across human cell–cell interfaces. By constructing interaction “fingerprints” for 41 distinct interfaces and quantifying their similarity using the Jaccard index, we reveal extensive heterogeneity in adhesion PPI landscapes. Modularity-based community detection identifies four biologically meaningful interface communities, reflecting shared adhesion strategies shaped by cellular identity and tissue context. Despite this diversity, we uncover a small set of PPIs conserved across multiple communities that assemble into recurrent network motifs. Structural modeling reveals how these motifs are dynamically regulated through competition and cooperation at overlapping or distinct binding interfaces. Finally, we demonstrate how disease-associated mutations perturb these interaction dynamics, providing mechanistic insight into pathological signaling. Our work establishes a systems-level and structural paradigm for understanding how cell-type-specific expression programs and conserved molecular modules together shape the organization and function of cell–cell adhesion networks.

## Introduction

Cell–cell communication underlies a wide range of biological processes, including tissue development [1], immune responses [2–5], and neural function [6–8]. These processes are largely mediated by cell adhesion molecules (CAMs) expressed on the surfaces of individual cells [8–11]. Dynamic interactions among CAMs on neighboring cells drive their organization into physiologically meaningful patterns, such as those observed during embryonic development and in the formation of the immunological synapse. Mutations in these proteins can alter their interaction properties, disrupt normal spatial organization, and ultimately lead to pathological consequences. In a multicellular organism, diverse cell types coexist and interact, and each cell type expresses a distinct repertoire of CAMs. As a result, cell–cell interfaces are highly heterogeneous, with different combinations of CAMs engaging in protein–protein interactions (PPIs) across opposing membranes. These interactions are often multivalent and cooperative, involving multiple binding domains and dynamic conformational changes [12–15]. Consequently, the same CAM can participate in different interaction networks depending on cellular context, leading to distinct spatial organizations and signaling outcomes [16]. Despite extensive experimental characterization of individual protein interactions, how CAMs collectively give rise to diverse interaction patterns at different cell–cell interfaces remain poorly understood.

At the same time, a substantial body of experimental evidences on the molecular basis of cell adhesion has appeared in a wide range of studies, which have been extensively documented in the literature and curated into a wide range of publicly accessible databases [17–19]. Leveraging information from these resources can provide an opportunity for integrative analysis, therefore enabling the construction of a comprehensive view of cell type–specific interactions among cell adhesion molecules. Additionally, relative to resource-intensive and time-consuming experimental techniques, computational approaches offer unique advantages for a wide range of applications, including the identification of latent patterns within complex biological systems [20–25]. In particular, the rapid development of artificial intelligence (AI) has attracted tremendous attention. For example, methods such as AlphaFold [26] and RoseTTAFold [27] have achieved remarkable accuracy in predicting protein tertiary structures. Utilizing these methods can help us gain structural insights at an unprecedented scale and accelerate the understanding of protein function and interactions, such as elucidating how disease-associated mutations alter protein–protein interactions. These curated online databases and AI-enabled tools can be effectively harnessed to explore how PPI networks of CAMs at cell-cell interfaces are shaped.

In this work, the PPI is defined as a physical contact between two protein structures. When two proteins are expressed above the selected threshold in the corresponding cell types, co-localized at the plasma membrane, and both function directly in cell-cell adhesion, we assume that they are likely to form a physical contact at that cell-cell interface. We identified more than 1000 PPIs between human CAMs and 41 distinct cell-cell interfaces from previous manually curated databases. Because the expression profiles of these CAMs differ across cell lines, for each type of cell–cell interface, the set of PPIs in which both CAMs are coherently expressed on the surfaces of two interacting cells forms a unique fingerprint. The similarities among different cell–cell interfaces can therefore be quantified using these fingerprints. By applying a modularity-based classification method using the Clauset–Newman–Moore (CNM) community detection algorithm [28], we identified three communities of cells based on the computed similarities between all pairs of cell-cell interfaces. We then focused on PPIs conserved across all communities. These conserved PPIs form several small network motifs. We modeled the structures of protein complexes within these motifs and, based on the resulting structural models, analyzed potential overlap among binding interfaces and predicted binding affinities. Finally, we assessed the effects of disease-associated mutations on these PPIs. Together, this work reveals how cell-type-specific CAM expression shapes distinct yet modular cell-cell adhesion networks and discovered conserved structural motifs underlying core adhesion mechanisms. Our computational study therefore can make complementary contributions to experimentalists by providing a systems-level and structural framework for interpreting CAM interactions in specific cellular interfaces and prioritizing PPIs for functional validation.

## Results

We first selected a diverse set of cell–cell interfaces from the CITEdb database [29]. CITEdb records 728 pairs of human cell–cell interactions across a wide range of biological contexts, including immune responses, the bone microenvironment, and carcinogenesis. From these data, we identified 41 unique cell–cell interfaces, as summarized in **Table 1**. For example, one interface is between fibroblasts and cardiomyocytes, which plays a critical role in maintaining heart function. Other interfaces include those between macrophages and endothelial cells, which are essential for regulating inflammation, immune responses, and blood vessel formation, as well as interactions between endothelial cells and keratinocytes, which are crucial for skin homeostasis and wound healing. In parallel, we explored the Cellinker database [30] and retained all relevant PPIs. Cellinker is a curated platform that catalogs ligand–receptor interactions mediating intercellular communication in humans. From this database, we excluded PPIs that lack stable physical contacts between cells and instead focused on interactions in which both proteins are localized on the plasma membrane and function directly in cell–cell adhesion. Plasma-membrane localization was defined operationally based on curated protein annotation rather than by new image-based colocalization analysis in this study. Specifically, a protein was considered plasma-membrane localized if it was annotated as a cell-surface, cell-membrane, or plasma-membrane protein in the source interaction database. Applying these criteria yielded a final set of 1,744 PPIs. One example of these PPIs from the list is the homophilic interaction of N-cadherin (CDH2), which forms the foundation of adherens junctions and is essential for maintaining tissue architecture, particularly in neural and mesenchymal tissues. Another example is the heterophilic interaction between endoglin (ENG) and CDH5 (vascular endothelial cadherin, VE-cadherin), which plays a key role in regulating endothelial cell adhesion, polarity, and vascular integrity.

**Table 1:** All cell-cell interfaces identified from this study.

|  |  |  |
|---|---|---|
| **4** | endothelial cell | adipocyte |
| **5** | glial cell | glial cell |
| **6** | endothelial cell | cardiomyocyte |
| **7** | alveolar cell | fibroblast |
| **8** | alveolar cell | endothelial cell |
| **9** | fibroblast | alveolar cell |
| **10** | endothelial cell | fibroblast |
| **11** | cardiomyocyte | fibroblast |
| **12** | endothelial cell | smooth muscle cell |
| **13** | adipocyte | macrophage |
| **14** | fibroblast | fibroblast |
| **15** | macrophage | smooth muscle cell |
| **16** | cardiomyocyte | endothelial cell |
| **17** | smooth muscle cell | macrophage |
| **18** | keratinocyte | fibroblast |
| **19** | macrophage | keratinocyte |
| **20** | fibroblast | keratinocyte |
| **21** | endothelial cell | macrophage |
| **22** | macrophage | adipocyte |
| **23** | hepatocyte | endothelial cell |
| **24** | macrophage | cardiomyocyte |
| **25** | macrophage | fibroblast |
| **26** | fibroblast | endothelial cell |
| **27** | alveolar cell | macrophage |
| **28** | keratinocyte | keratinocyte |
| **29** | endothelial cell | glial cell |
| **30** | hematopoietic cell | fibroblast |
| **31** | endothelial cell | hematopoietic cell |
| **32** | endothelial cell | hepatocyte |
| **33** | endothelial cell | endothelial cell |
| **34** | hematopoietic cell | hematopoietic cell |
| **35** | fibroblast | chondrocyte |
| **36** | hepatocyte | hepatocyte |
| **37** | cardiomyocyte | smooth muscle cell |
| **38** | smooth muscle cell | smooth muscle cell |
| **39** | smooth muscle cell | endothelial cell |
| **40** | macrophage | glial cell |
| **41** | endothelial cell | keratinocyte |

Protein expression levels vary across different cell types. Consequently, a given pair of proteins from the list may not interact at a specific cell–cell interface if one or both proteins are not expressed, or are expressed at very low levels, in the corresponding cell types. Accordingly, we retrieved protein expression levels for all human proteins across multiple human cell line types from the Human Protein Atlas database [31]. We subsequently incorporated the expression data into our framework to determine cell-adhesion PPIs that could plausibly occur at each specific cell–cell interface as follows. For each type of the 41 cell–cell interfaces, candidate interactions from the list of 1,744 cell-adhesion PPIs were retained only if both interacting proteins in the pair exhibited either medium or high expression levels in the corresponding cell types, while interactions involving proteins with low or undetectable expression were excluded. This filtering procedure allowed us to identify protein–protein interactions that are biologically plausible at specific cell–cell interfaces. The expression-level categories were adopted from the normalized RNA-seq expression atlas data [32]: high expression was defined as greater than 1000 TPM (Transcripts Per Million) or FPKM (Fragments Per Kilobase of transcript per Million mapped reads), medium expression as 11–1000 TPM or FPKM, low expression as 0.5–10 TPM or FPKM, and not detected or below cutoff as less than 0.5 TPM or FPKM. This threshold was not tuned to obtain a particular network structure, but was used as a predefined abundance cutoff to remove protein pairs unlikely to form physical contacts because one or both components were insufficiently expressed.

As a result, each of the 41 cell–cell interfaces is defined by a pair of interacting cell types and is represented by a distinct interaction “fingerprint.” Each fingerprint is constructed from the same reference set of 1,744 cell adhesion PPIs derived from Cellinker, which can be expressed as a 1,744-dimensional binary vector. Each dimension corresponds to a specific protein pair: a value of 1 indicates that both proteins meet the medium- or high-expression criterion in the corresponding interacting cell types, whereas a value of 0 indicates that the pair does not pass this filter. Thus, 41 denotes the number of cell–cell interfaces analyzed, while 1,744 denotes the number of candidate PPI features used to describe each interface. These fingerprints summarize the computationally inferred adhesion interaction repertoire of each interface and enable quantitative comparisons across interfaces. The complete list of 1,744 candidate PPIs, including the identities of both interacting proteins, is provided in the **Supplemental Materials**.

Given the fingerprints of two cell-cell interfaces, we quantified their similarity by calculating the Jaccard index [33] of their two corresponding list of highly expressed cell adhesion PPIs. It is a measure of similarity between two sets, defined as the ratio of the size of their intersection to the size of their union. This index, ranged from 0 to 1, is a good metric to quantify the degree of overlap between two sets of interactions, independent of their absolute sizes. The specific definition of the index is provided in the **Methods** section. The calculated values for all pairs of cell–cell interfaces are presented in the **Supplemental Materials**. The average value of all calculated indices is 0.22, and the overall distribution is shown in **Figure 1**. This result confirms that PPIs expressed across different cell–cell interfaces are highly diverse. Specifically, we found that the most similar interfaces are those between two macrophages and between macrophages and fibroblasts, with a Jaccard index of 0.511, indicating that more than half of the PPIs overlap between these two interfaces. On the other hand, the most distinctive interfaces are those between smooth muscle cells and between fibroblast and chondrocyte, with a Jaccard index of 0.029, indicating few PPIs overlap between these two interfaces.

**Figure 1.**
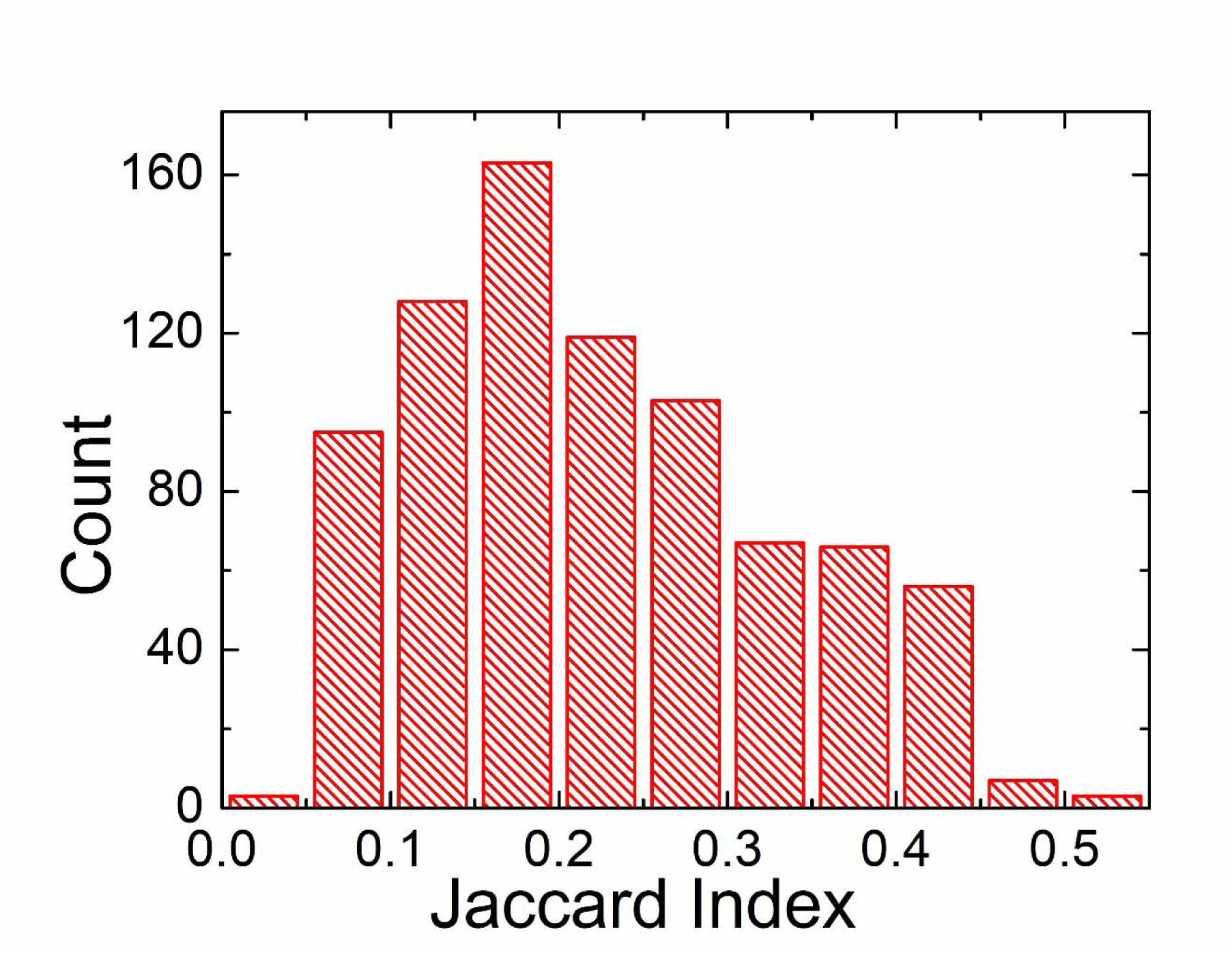
Distribution of pairwise similarity scores among cell-cell interfaces based on retained cell-adhesion protein-protein interaction fingerprints. Each of the 41 cell-cell interfaces was represented by an interaction “fingerprint,” defined as the set of candidate cell-adhesion protein-protein interactions (PPIs) retained for that interface after filtering for plasma-membrane localization, cell-cell adhesion function, and medium or high expression of both proteins in the corresponding cell types. Pairwise similarity between two interfaces was quantified using the Jaccard index, calculated as the number of shared retained PPIs divided by the total number of unique retained PPIs present in either interface. The Jaccard index ranges from 0 to 1, where 0 indicates no shared retained PPIs and 1 indicates identical PPI fingerprints. The histogram summarizes the distribution of Jaccard index values across all pairwise comparisons among the 41 cell-cell interfaces, illustrating the overall heterogeneity of adhesion PPI landscapes across cell-cell interfaces.

We speculate that macrophage–macrophage and macrophage–fibroblast interfaces tend to be similar because macrophages use a relatively conserved set of adhesion and immune-related CAMs (e.g., integrins, ICAMs, selectins) to interact with many different neighboring cell types. Fibroblasts, especially in inflamed or remodeling tissues, often express complementary ligands for these same CAMs. As a result, the PPIs mediating macrophage–macrophage and macrophage–fibroblast contacts overlap substantially, reflecting shared mechanisms for immune surveillance, migration, and tissue remodeling [34]. In contrast, fibroblast–chondrocyte and smooth muscle cell–smooth muscle cell interfaces are more specialized and context dependent. Chondrocytes reside in cartilage and rely on a distinct set of adhesion molecules adapted to a dense extracellular matrix environment [35], while fibroblasts primarily mediate stromal organization and matrix production [36]. Similarly, smooth muscle cells form highly specialized homotypic contacts that support contractility and mechanical coupling, involving CAMs that are not widely shared with other cell types [37]. These specialized expression programs lead to largely distinct CAM repertoires and, consequently, highly different PPI landscapes at these interfaces. In short, interfaces involving immune cells are more promiscuous and conserved, whereas interfaces between structurally or mechanically specialized cells are more cell-type-specific, resulting in divergent adhesion PPI patterns.

After we quantified the similarity between pairs of cell–cell interfaces using the Jaccard index, we used these similarity values as input to the CNM modularity-based community detection algorithm [28]. This approach groups cell–cell interfaces into communities by maximizing network modularity and does not require user-defined parameters, providing an objective and data-driven classification of interface similarity. More details of the CNM algorithm are described in the **Methods** section. As shown in **Figure 2**, cell–cell interfaces can be classified into four distinct communities based on the similarity of their cell adhesion PPI fingerprints, revealing clear biological organization underlying CAM-mediated interactions. Communities 1 and 2 are both enriched for interfaces involving fibroblasts, macrophages, and other immune or stromal cells, reflecting their central roles in tissue remodeling, inflammation, and immune surveillance. Community 1 primarily consists of heterotypic interfaces linking parenchymal cells, such as cardiomyocytes, with stromal or vascular cells, including fibroblasts and endothelial cells. These interactions support tissue-level coordination, structural organization, and physiological function, and are characterized by moderately overlapping but context-dependent adhesion mechanisms. In contrast, Community 2 is dominated by immune and epithelial–stromal interfaces, such as macrophage–macrophage, macrophage–fibroblast, macrophage–keratinocyte, and fibroblast–fibroblast interactions. These interfaces are associated with highly dynamic processes requiring frequent cell contact and migration, leading to a higher degree of overlap in CAM-mediated PPIs driven by recurrent use of immune-related adhesion molecules.

**Figure 2.**
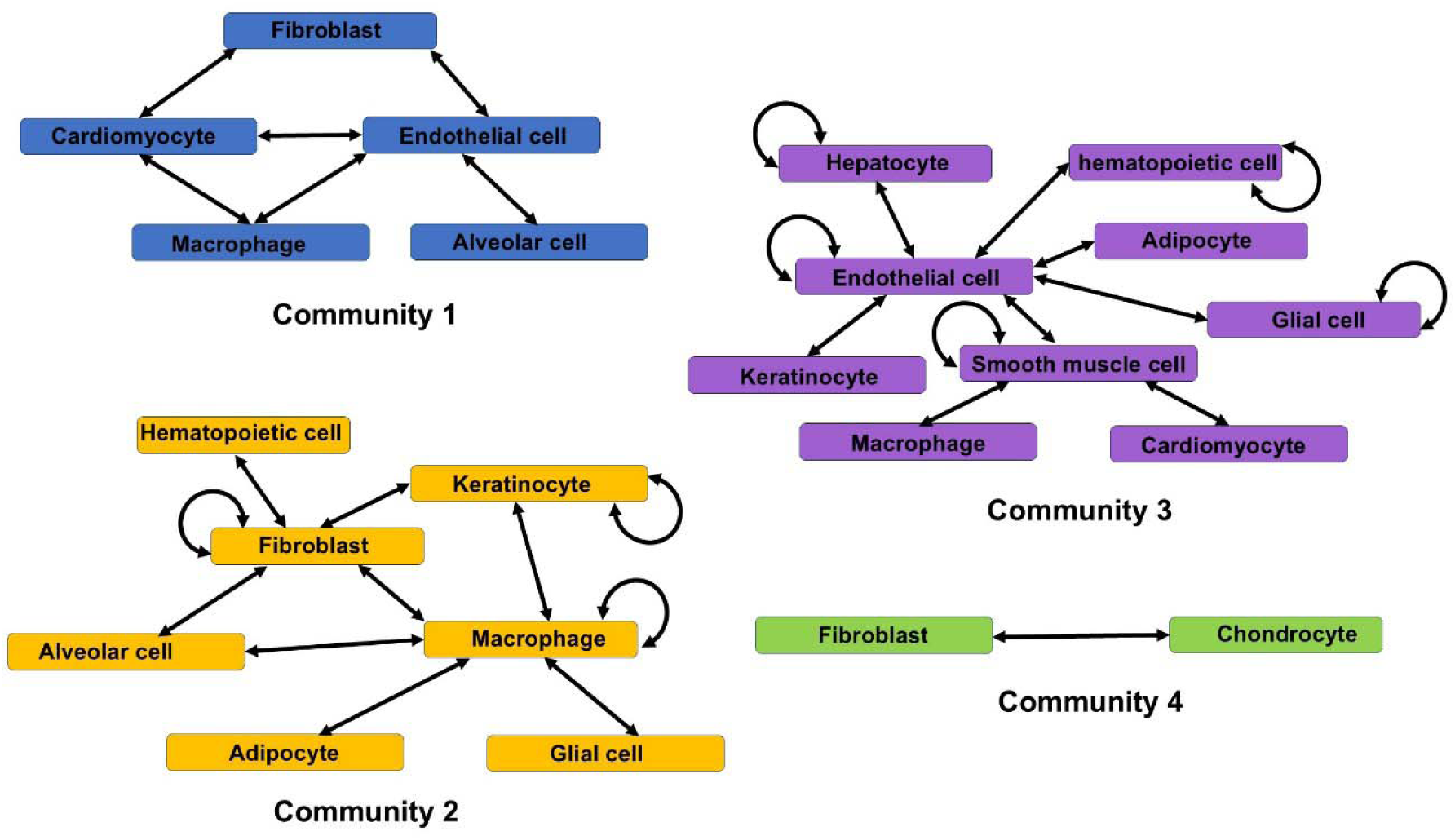
Network-based classification of cell-cell interfaces into communities using the Clauset-Newman-Moore (CNM) algorithm. The figure shows how the 41 cell-cell interfaces cluster into four network communities based on similarity of their cell-adhesion PPI fingerprints. In this context, a “community” refers to a group of cell-cell interfaces whose retained adhesion PPI sets are more similar to each other than to those of interfaces in other groups. Each interface was compared with every other interface using the Jaccard index, defined as the number of shared retained PPIs divided by the number of unique PPIs present in either interface. These pairwise Jaccard values were used as edge weights in an interface similarity network, where each node represents one cell-cell interface and stronger edges indicate greater overlap in retained adhesion PPIs. Communities were identified using the CNM modularity-based community detection algorithm, which partitions the network by maximizing the density of connections within groups relative to connections between groups. The resulting four communities reflect distinct but partially overlapping adhesion strategies associated with different cell-type combinations and tissue contexts.

Community 3 is distinct from the first two and is enriched for interfaces involving endothelial cells, smooth muscle cells, and parenchymal cell types. This community includes both heterotypic and homotypic interactions that support vascular integrity, barrier function, and mechanical coupling. The prominence of homotypic interfaces suggests stable, cell-type-specific adhesion programs tailored to maintaining tissue structure and function. Finally, community 4 only contains a single fibroblast–chondrocyte interface, highlighting a highly specialized adhesion profile consistent with the unique extracellular matrix–rich environment of cartilage. Together, these four communities demonstrate that cell–cell adhesion networks are organized in a modular manner, with each community reflecting a characteristic adhesion strategy shaped by cellular identity, tissue context, and mechanical demands. More details about the four cell-cell interface communities are presented in **Table 2**.

**Table 2:** The cell-cell interface communities from the CNM classification results.

| Community 1 |  |
|---|---|
| Fibroblast | cardiomyocyte |
| macrophage | endothelial cell |
| endothelial cell | cardiomyocyte |
| alveolar cell | endothelial cell |
| endothelial cell | fibroblast |
| macrophage | cardiomyocyte |
| Community 2 |  |
| macrophage | macrophage |
| alveolar cell | fibroblast |
| adipocyte | macrophage |
| fibroblast | fibroblast |
| keratinocyte | fibroblast |
| macrophage | keratinocyte |
| macrophage | fibroblast |
| alveolar cell | macrophage |
| keratinocyte | keratinocyte |
| hematopoietic cell | fibroblast |
| macrophage | glial cell |
| Community 3 |  |
| endothelial cell | adipocyte |
| glial cell | glial cell |
| endothelial cell | smooth muscle cell |
| macrophage | smooth muscle cell |
| hepatocyte | endothelial cell |
| endothelial cell | glial cell |
| endothelial cell | hematopoietic cell |
| endothelial cell | endothelial cell |
| hematopoietic cell | hematopoietic cell |
| hepatocyte | hepatocyte |
| cardiomyocyte | smooth muscle cell |
| smooth muscle cell | smooth muscle cell |
| endothelial cell | keratinocyte |
| Community 4 |  |
| fibroblast | chondrocyte |

Based on the above classification of cell–cell interfaces, we identified a small subset of PPIs that are conserved across the first three major cell–cell interface communities from the full set of 1,733 cell-adhesion PPIs in the database. The full list can be found in **Table 3**. Notably, some of these conserved PPIs organize into several recurrent network motifs, each composed of well-characterized CAMs, as illustrated in **Figure 3**. These recurrent motifs likely represent core adhesion and signaling modules that are reused across diverse cellular contexts. The first motif is centered on FGFR1 and includes interactions with multiple CAMs and receptor-like proteins, together with a densely interconnected NECTIN subnetwork. As a receptor tyrosine kinase that integrates growth factor signaling with cell adhesion and migration, FGFR1 occupies a hub position, suggesting a coordinating role in linking NECTIN-mediated junctional adhesion with growth factor-dependent signaling pathways.

**Figure 3.**
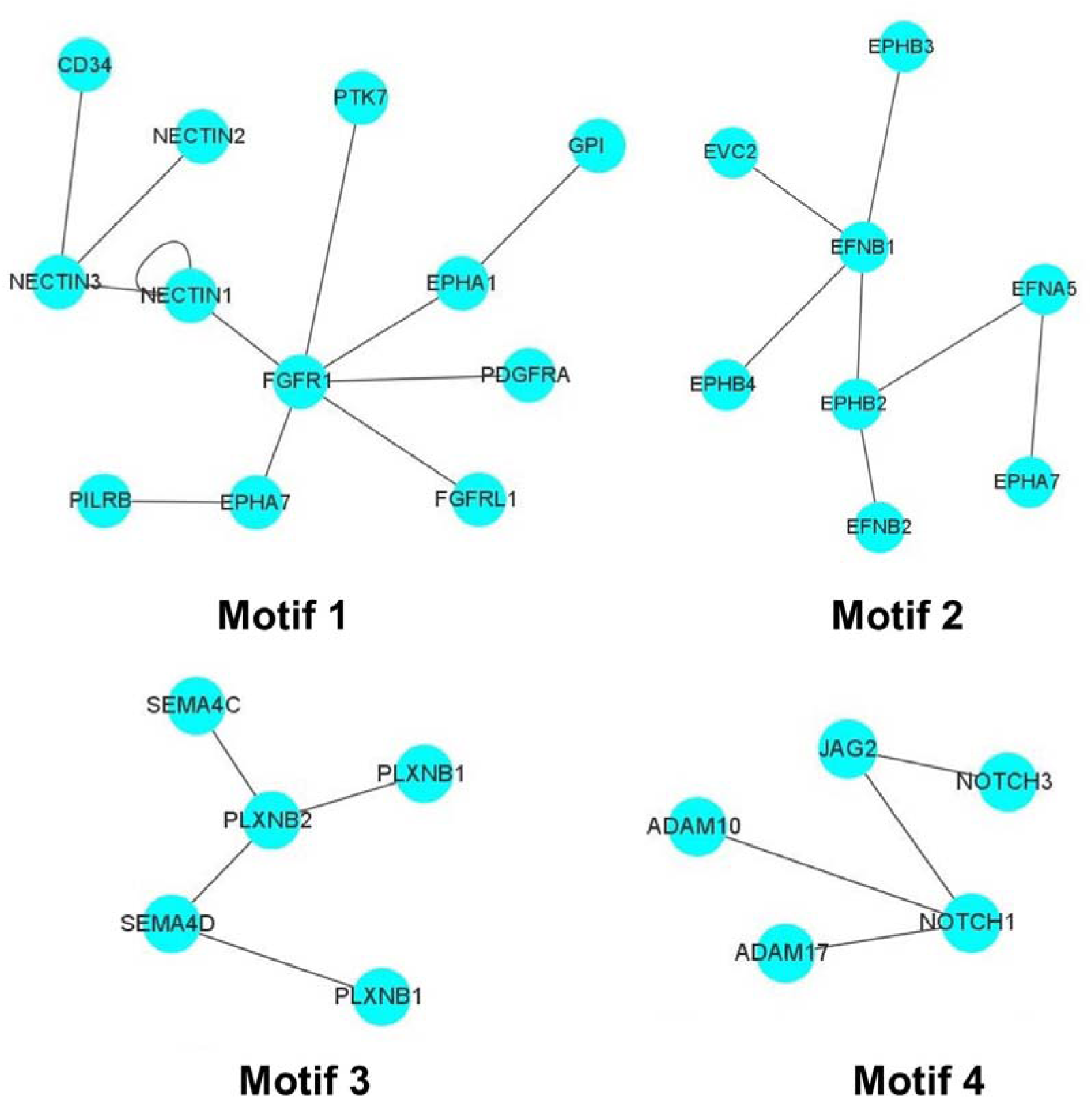
Recurrent network motifs formed by cell-adhesion PPIs conserved across the major cell-cell interface communities. The figure shows conserved protein-protein interaction motifs identified from the subset of candidate cell-adhesion PPIs shared across the three major multi-interface communities defined in Figure 2. Nodes represent cell adhesion molecules, receptors, ligands, or associated signaling proteins, and edges represent retained candidate PPIs that are supported by curated interaction databases and passed the expression and localization filters used in this study. These conserved interactions form several recurrent molecular modules, including FGFR-associated interactions, Eph-ephrin interactions, semaphorin-plexin interactions, nectin-associated interactions, and Notch-pathway interactions. The presence of these motifs across multiple interface communities suggests that diverse cell-cell interfaces reuse a limited number of conserved adhesion and signaling modules, despite differences in cell-type composition and overall adhesion PPI fingerprints.

**Table 3:** All PPIs conserved across all three major cell-cell interface communities.

| UniPort ID of Protein 1 | UniPort ID of Protein 2 | UniPort ID of Protein 1 | UniPort ID of Protein 2 |
|---|---|---|---|
| ADAM10 | NOTCH1 | ANXA2 | DYSF |
| SEMA4D | PLXNB2 | SIGLEC5 | IFNGR1 |
| EDNRA | GNAI2 | JAG2 | NOTCH1 |
| EFNA3 | EPHA1 | JAG2 | NOTCH3 |
| EFNA5 | EPHA7 | ADAM17 | NOTCH1 |
| EFNA5 | EPHB2 | SEMA6A | PLXNA2 |
| EFNB1 | EPHB2 | SEMA5A | PLXNA2 |
| EFNB1 | EPHB3 | SEMA4D | PLXNB1 |
| EFNB1 | EPHB4 | PLXNB1 | PLXNB2 |
| EFNB2 | EPHB2 | NECTIN3 | NECTIN1 |
| EPHA1 | FGFR1 | NECTIN1 | NECTIN1 |
| EPHA1 | GPI | NECTIN3 | NECTIN2 |
| EPHA7 | FGFR1 | TNFSF13 | SDC2 |
| GRB7 | ERBB3 | MMP14 | DDR1 |
| PA2G4 | ERBB3 | MMP15 | DDR1 |
| ERBB4 | ADAM17 | ESR1 | CAV1 |
| PDGFRA | FGFR1 | GNAI2 | CAV1 |
| FGFRL1 | FGFR1 | ESAM | ESAM |
| PTK7 | FGFR1 | CD9 | CD36 |
| NECTIN1 | FGFR1 | MMP14 | CD44 |
| FGFR1 | SDC4 | ITGA7 | CD151 |
| PTCH1 | GPC5 | GPC6 | FGFRL1 |
| FGFR2 | SDC4 | TGOLN2 | BTN3A1 |
| SEMA4C | PLXNB2 | EFNB1 | EVC2 |
| GPI | AMFR | EPHA7 | PILRB |
| GNAI2 | PTPRU | FLT4 | NRP2 |
| IGF1R | GNAI2 | CD34 | NECTIN3 |
| ANXA1 | DYSF |  |  |

The second motif captures a conserved interaction network between ephrin ligands and Eph receptors. Given the established role of Eph–ephrin signaling in contact-dependent communication, cell positioning, and boundary formation, the recurrence of this motif across communities highlights its fundamental contribution to regulating adhesion strength and directional cellular responses through combinatorial signaling. The third motif consists of interactions among plexins and semaphorins, a signaling system traditionally associated with axon guidance but increasingly recognized for its roles in immune regulation, cell migration, and adhesion dynamics [38]. This motif likely represents a conserved module for modulating repulsive or context-dependent adhesive cues at cell–cell interfaces. The final motif involves key components of the Notch pathway, including ligand–receptor interactions and proteolytic processing of NOTCH receptors. As a prototypical contact-dependent signaling system, this motif directly links physical cell–cell contact to transcriptional regulation and cell fate decisions.

Together, these motifs suggest that cell–cell adhesion networks are organized around a limited set of reusable signaling–adhesion modules, in which CAMs function not only as structural connectors but also as hubs that integrate mechanical adhesion with signaling pathways controlling tissue organization and cell behavior.

The network motifs discussed above provide only a static estimate of the probability that these proteins may interact with one another. At real cell–cell interfaces, however, protein–protein interactions (PPIs) within a motif can either coexist simultaneously or compete with each other, depending on whether their binding interfaces overlap. Overlapping interfaces imply mutually exclusive interactions, whereas distinct interfaces permit simultaneous binding and the formation of higher-order complexes. To obtain a more dynamic and mechanistic perspective, we integrated structural information into the analysis of cell-adhesion PPIs.

As an illustrative example, we focused on the conserved network hub FGFR1. To investigate how FGFR1 coordinates multiple adhesion and signaling partners at the structural level, we analyzed the overlap of protein–protein binding interfaces among several FGFR1-centered interactions, including FGFR1–FGFRL1, FGFR1–EPHA1, FGFR1–NECTIN1, FGFR1–L1CAM, FGFR1–NCAM1, and FGFR1–FGFR1. For each PPI, we first generated structural models of the corresponding protein complexes using AlphaFold 3. These models are shown in **Figure 4a**, highlighting FGFR1 in green and its various binding partners in other distinct colors. Binding interfaces were then defined by extracting residues whose side-chain atoms were within 3 Å of any atom from the interacting partner in the predicted complex. Interface overlap between two PPIs was assessed by comparing the sets of FGFR1 residues involved in binding, allowing us to determine whether distinct partners compete for the same structural surface on FGFR1.

**Figure 4.**
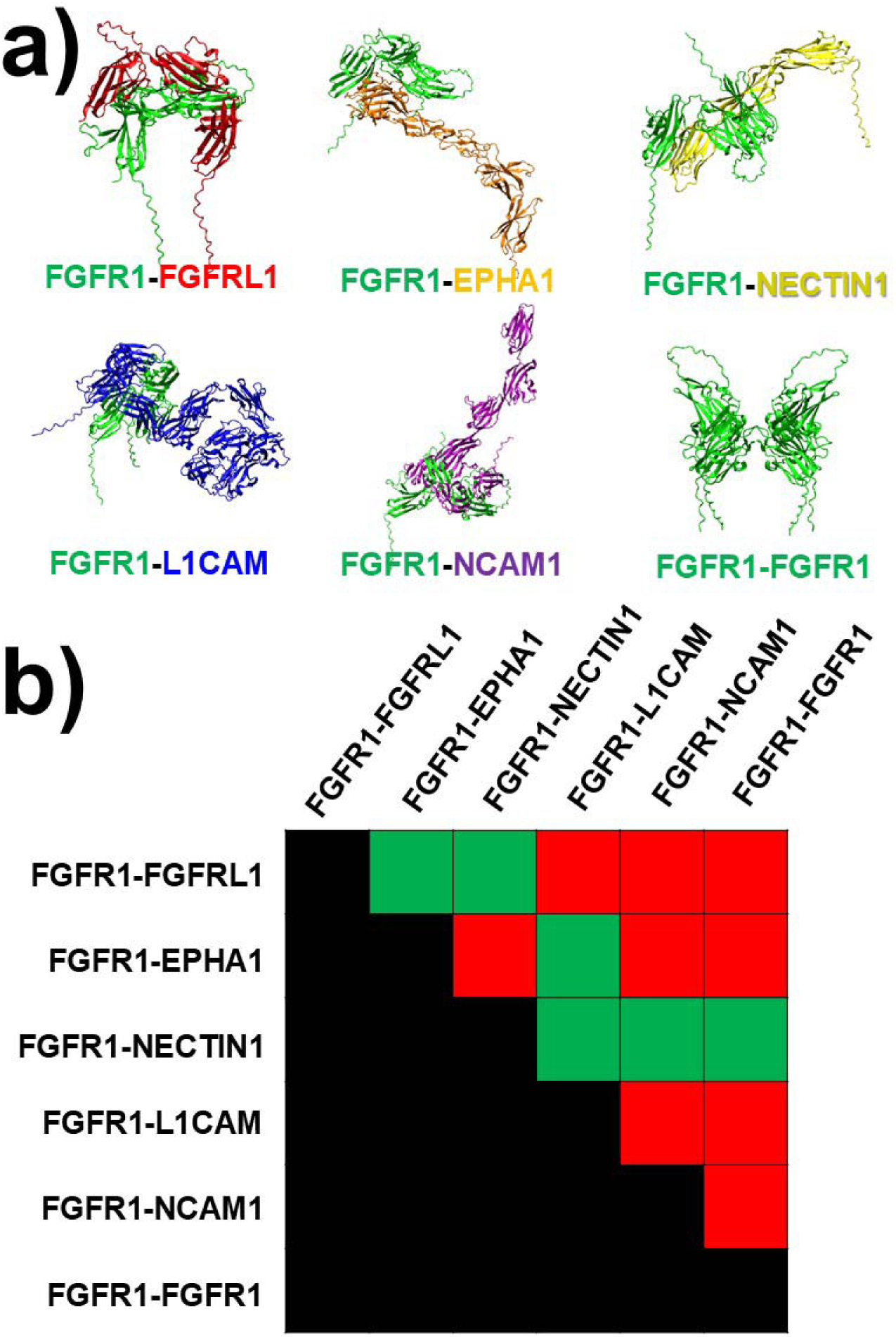
Structural analysis of FGFR1-centered protein-protein interactions reveals potential competition or coexistence among binding partners. (a) Predicted structural models of FGFR1-containing protein complexes generated using AlphaFold 3. FGFR1 is shown in green, and each binding partner is shown in a distinct color. The analyzed FGFR1-centered complexes include FGFR1-FGFRL1, FGFR1-EPHA1, FGFR1-NECTIN1, FGFR1-L1CAM, FGFR1-NCAM1, and FGFR1-FGFR1. For each predicted complex, the FGFR1 binding interface was defined as the set of FGFR1 residues containing at least one side-chain atom within 3.0 Å of any atom from the partner protein. (b) Pairwise comparison of FGFR1 binding interfaces across the modeled complexes. Each cell in the matrix compares two FGFR1-centered PPIs and indicates whether their FGFR1 binding interfaces overlap. Red cells indicate overlapping binding interfaces, suggesting that the two partners likely compete for the same or nearby structural surface on FGFR1 and therefore may be mutually exclusive. Green cells indicate non-overlapping interfaces, suggesting that the two interactions may be able to coexist simultaneously on FGFR1. This analysis distinguishes candidate PPIs that share the same FGFR1 binding surface from those that may support cooperative or higher-order complex formation.

Using this approach, we constructed a table to indicate whether the binding interfaces of any two PPIs overlap. As shown in **Figure 4b**, red cells denote pairs of PPIs with overlapping binding interfaces, indicating mutually exclusive interactions, whereas green cells denote non-overlapping interfaces, indicating that the interactions can potentially occur simultaneously. We found that the majority of FGFR1 interactions exhibit extensive interface overlap. In particular, interactions involving FGFRL1, EPHA1, L1CAM, NCAM1, and FGFR1 itself largely share overlapping binding surfaces on FGFR1. This widespread overlap suggests that FGFR1 acts as a competitive interaction hub, in which binding to one partner precludes simultaneous association with others. Such mutual exclusivity implies that FGFR1-mediated adhesion and signaling are tightly regulated in space and time, enabling cells to switch between alternative interaction states rather than engaging multiple partners concurrently. In contrast, the FGFR1–NECTIN1 interaction shows minimal overlap with most other FGFR1-centered PPIs. This distinct binding mode suggests that NECTIN1 can associate with FGFR1 without sterically hindering the binding of other partners. Given the established role of NECTINs in stabilizing cell–cell junctions [39], this observation supports a model in which NECTIN1 anchors FGFR1 at adhesive contacts while allowing FGFR1 to dynamically engage signaling receptors such as Ephs or other cell adhesion molecules.

Together, these results reveal a hierarchical organization of FGFR1 interactions: most partners compete for a common binding interface, enabling selective and switch-like signaling, whereas NECTIN1 binds through a distinct interface, potentially facilitating cooperative complex assembly at cell–cell junctions. This structural framework provides mechanistic insight into how FGFR1 integrates adhesion and signaling functions at cell–cell interfaces.

Based on the structural models, we computationally estimated the binding affinity of interactions between FGFR1 and its major binding partners. The calculated binding free energies (ΔG) and dissociation constants (Kd) (**Table 4**) reveal a broad spectrum of interaction strengths between FGFR1 and its major binding partners, spanning nearly nine orders of magnitude in affinity. This wide dynamic range suggests that FGFR1 participates in both stable structural interactions and transient regulatory interactions, depending on the partner involved. First, FGFR1 homo-dimerization exhibits the strongest affinity, consistent with its well-established role as a receptor tyrosine kinase that requires dimerization for activation. This exceptionally tight interaction indicates that FGFR1–FGFR1 association is likely a dominant and highly stable state once receptors are brought into proximity, for example through ligand binding or adhesion-mediated clustering. Among heterotypic interactions, FGFR1 binding to FGFRL1 and L1CAM also shows very high affinity. These strong interactions are consistent with roles in stabilizing receptor complexes at the cell surface and suggest that FGFRL1 and L1CAM may act as structural scaffolds or modulators that reinforce FGFR1 localization and signaling competence at cell–cell junctions. In contrast, interactions with EPHA1 and NCAM1 are of intermediate strength, while the FGFR1–NECTIN1 interaction is relatively weak. Notably, this weaker affinity aligns with our structural analysis showing that NECTIN1 binds FGFR1 through a largely non-overlapping interface. Together, these features suggest that NECTIN1 may function as a dynamic, reversible tether, anchoring FGFR1 at adhesive contacts without outcompeting stronger signaling or scaffolding partners.

**Table 4:** Calculated binding affinities of interactions between wild-type or mutated FGFR1 and its various binding partners.

| **Protein** | **Binding Partners** | **ΔG(kcal mol-1)** | **Kd(M)** |
|---|---|---|---|
| **FGFR1** | FGFRL1 | -18.8 | 1.6e-14 |
| **FGFR1** | EPHA1 | -11.3 | 5.6e-9 |
| **FGFR1** | NECTIN1 | -9.0 | 2.4e-7 |
| **FGFR1** | L1CAM | -17.1 | 2.7e-13 |
| **FGFR1** | NCAM1 | -14.3 | 3.5e-11 |
| **FGFR1** | FGFR1 | -30.8 | 2.6e-23 |
| **FGFR1(D108A)** | FGFRL1 | -19.6 | 4.6e-15 |

Finally, we investigated how mutations that perturb protein–protein binding interfaces and affinities could lead to pathological consequences [40]. For example, one FGFR1 gene variant, D129A, has been identified as a cause of Kallmann syndrome, a disorder characterized by hypogonadotropic hypogonadism, a condition marked by impaired production of gonadotropin-releasing hormones that are essential for normal sexual development [41]. The D129 residue resides at the binding interface between FGFR1 and its partner, FGFRL1. Through structural modeling and binding affinity calculations of the mutant complex, we observed that the D129A substitution strengthens the interaction between FGFR1 and FGFRL1 compared to the wild-type (**Table 4**). This increase in affinity suggests that the mutation enhances the stability of the FGFR1-FGFRL1 complex, potentially disrupting normal signaling dynamics. As illustrated in **Figure 5**, for the FGFR1 receptor to transmit the signals needed for sexual development, it must pair with itself to form an active “homodimer.” FGFRL1 acts as a “decoy” receptor because it lacks the machinery to send signals. We suggest that the D129A mutation strengthens the bond between FGFR1 and this decoy. This essentially traps functional FGFR1 molecules in dead-end complexes, preventing them from forming the active pairs required for proper signaling, ultimately leading to the developmental failures seen in the disease.

**Figure 5.**
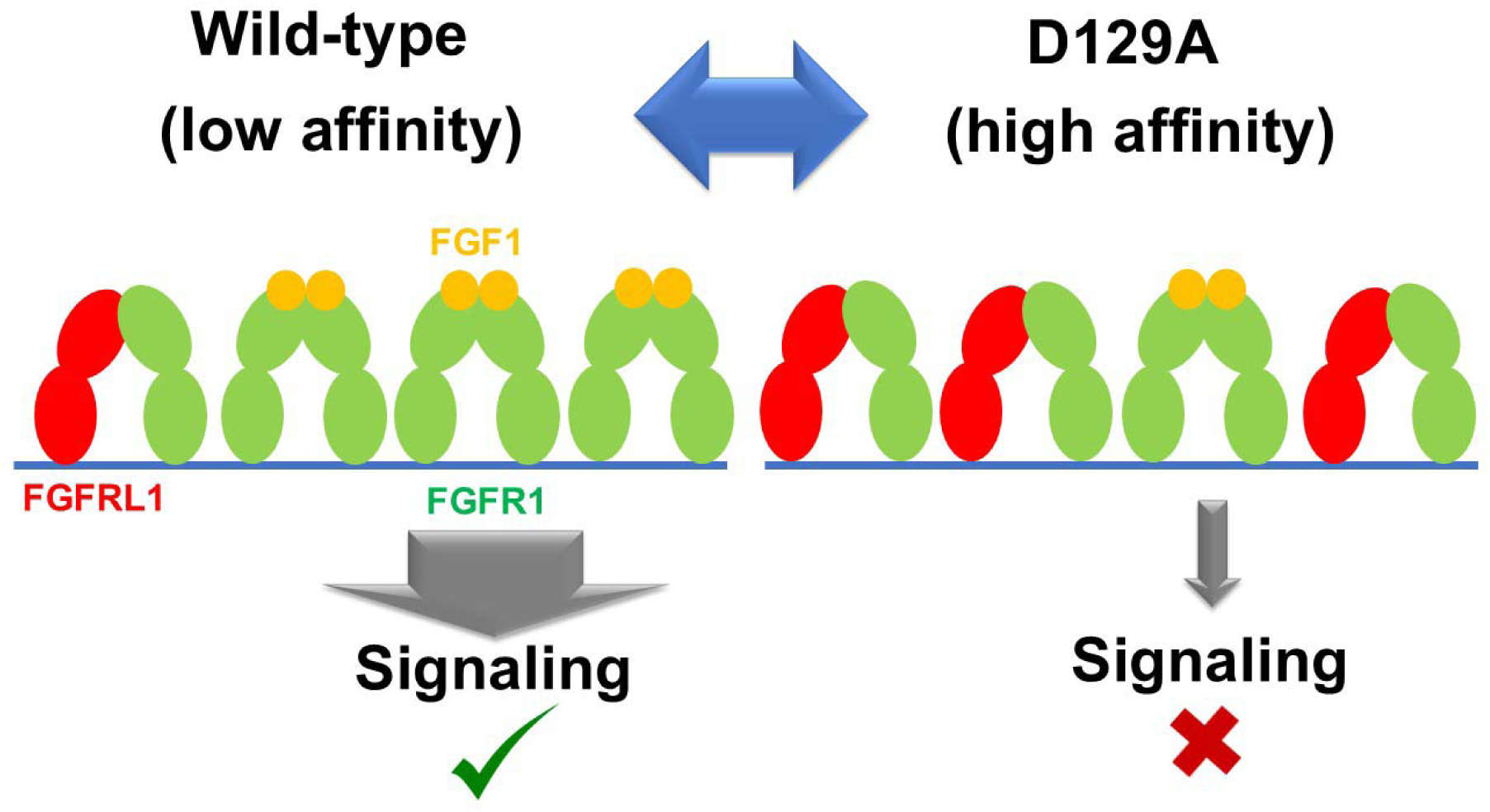
Proposed mechanism by which the FGFR1 D129A mutation alters FGFR1-FGFRL1 binding and perturbs FGFR1 signaling. The schematic illustrates how a disease-associated mutation in FGFR1 may alter the balance between productive FGFR1 signaling and nonproductive binding to FGFRL1. Under normal conditions, FGFR1 can form signaling-competent homodimers that promote downstream signaling required for normal developmental processes. FGFRL1 functions as a decoy-like FGFR-related protein because it can bind FGFR family members but lacks the intracellular kinase domain required for canonical signal transduction. Structural modeling and binding-affinity estimation suggest that the FGFR1 D129A mutation strengthens the FGFR1-FGFRL1 interaction relative to the wild-type complex. This increased affinity may stabilize nonproductive FGFR1-FGFRL1 complexes, reducing the availability of FGFR1 for productive homodimerization and downstream signaling. The model provides a possible structural mechanism linking altered FGFR1 binding behavior to disrupted signaling in disease.

## Concluding Discussions

In this study, we developed an integrative computational framework to systematically dissect cell–cell adhesion networks across diverse biological contexts. By combining curated cell–cell interaction databases, cell-type-specific expression profiles, network analysis, and structural modeling, we constructed interaction “fingerprints” for 41 distinct human cell–cell interfaces. Quantitative comparison of these fingerprints revealed substantial diversity in CAM-mediated PPIs, while modularity-based community detection uncovered four biologically meaningful communities that reflect shared adhesion strategies shaped by cellular identity, tissue context, and mechanical demands. These results demonstrate that cell–cell adhesion networks are organized in a modular and hierarchical manner rather than being randomly assembled.

Focusing on PPIs conserved across multiple communities, we identified a limited set of recurrent network motifs composed of well-characterized CAMs and signaling receptors, including FGFR, Eph–ephrin, semaphorin–plexin, and Notch modules. These motifs have established biological functions: nectin recognition contributes to intercellular adhesion [42], Eph–ephrin endocytosis enables contact-mediated repulsion [43], semaphorin–plexin signaling depends on receptor–ligand assembly [44], and Notch activation requires mechanical force [45]. Structural modeling further revealed how these motifs are dynamically regulated through competition and cooperation at the level of binding interfaces. In particular, FGFR1 emerged as a central hub whose interactions are governed by a hierarchy of binding affinities and interface overlaps, enabling selective partner engagement while allowing specific cooperative interactions, such as with NECTIN1. Experimental evidence that NCAM regulates FGFR1 trafficking, signaling, and migration provides a biological precedent for adhesion molecules modulating FGFR1 function [46]. However, the proposed FGFR1–NECTIN1 tethering mechanism and competition among modeled partners remain hypotheses requiring experimental validation. This perspective complements mesoscale simulations of cell adhesion [47, 48] by providing candidate molecular constraints for future simulations of adhesion dynamics.

Several limitations of this study should be acknowledged. For example, our PPI fingerprint definition relies on expression abundance as a filtering criterion and therefore may miss biologically relevant interactions involving lowly expressed proteins that are nevertheless stable, long-lived, or enriched at the plasma membrane. Protein stability, trafficking, turnover rate, and membrane retention can influence the effective protein abundance at cell-cell interfaces and may not be fully captured by transcript- or bulk protein-expression categories. Thus, some low-expression but high-stability CAMs may be excluded from the current analysis. Future extensions of this framework could incorporate protein half-life, surface-proteomics, spatial proteomics, or quantitative membrane-localization data to better estimate the availability of adhesion proteins at cell-cell interfaces. Algorithmically, our conclusions should be interpreted in the context of a similarity metric and modularity-based community detection. Reasonable alternative metrics or clustering algorithms may slightly alter the assignment of weakly connected boundary interfaces. However, because the conserved motif analysis focuses on PPIs shared across communities, the most recurrent molecular modules are expected to be less sensitive to these choices than the precise community boundaries. A systematic benchmarking of similarity metrics and community-detection algorithms will be an important future extension of this framework.

Moreover, the cell–cell interfaces analyzed here encompass different contact dynamics, ranging from transient encounters to persistent tissue-associated contacts. For example, interaction between macrophages, fibroblasts, and some glial populations can be highly motile [49]. Conversely, interfaces involving relatively stationary cells, including smooth muscle cells, adipocytes and endothelial cells, may support more persistent contacts, although contact stability depends on cellular state and tissue context [50]. Our interaction fingerprints describe the candidate adhesion PPIs potentially available when two cell types contact one another; they do not establish whether these contacts form stable junctions or quantify their duration, strength, or turnover. Consequently, interfaces with similar molecular fingerprints may exhibit different contact dynamics. Distinguishing these possibilities will require spatial and time-resolved measurements of cell contacts and adhesion organization.

Additionally, the interpretation of binding affinity was based on the computationally calculated values estimated by PRODIGY. It is a contact-based empirical method that has been calibrated and benchmarked using experimentally measured binding affinities from diverse protein–protein complexes; published benchmarking reported a strong correlation between predicted and experimental affinities (Pearson correlation r = 0.73; RMSE = 1.89 kcal mol^−1^) [51]. However, PRODIGY requires as input a three-dimensional structure of a protein complex and therefore assumes that a physically meaningful complex pose has already been specified. It is not designed to determine whether two arbitrary proteins, including proteins known not to interact, will form a complex in the absence of a plausible binding pose. Therefore, a negative control based on non-interacting proteins is impractical; forcing an artificial docking pose yields meaningless PRODIGY scores that cannot be experimentally validated. Accordingly, we use PRODIGY here to compare the relative strengths of modeled FGFR1-centered complexes rather than to classify interacting versus non-interacting protein pairs de novo. Very small K_d_ values, such as the predicted 2.6 × 10^−23^ M for FGFR1 homo-dimerization, should therefore be interpreted as an extreme ultra-tight apparent affinity predicted from a large contact-rich modeled interface, not as a literal experimentally measured solution K_d_. In addition, membrane confinement, local receptor density, avidity, and cellular regulation can all alter apparent binding behavior in cell-cell interfaces and are not fully captured by a three-dimensional solution-based K_d_ estimate.

Despite these limitations, the integrative framework presented here provides a coherent systems-level and structural foundation that can guide both targeted experiments and dynamic simulations of cell–cell adhesion. Looking forward, this framework can be readily extended to incorporate temporal expression dynamics, post-translational modifications, and mechanical forces at cell–cell interfaces. Experimentally, the predicted motifs and competitive interactions provide testable hypotheses for perturbation studies. More broadly, our work establishes a systems-level and structural paradigm for understanding how cell-type-specific expression programs and conserved molecular modules together shape the organization and function of cell–cell adhesion networks.

## Methods

### Online resources

To systematically characterize PPIs networks across diverse cell–cell interfaces, we integrated data from three primary public repositories. Cell–cell interaction data were obtained from CITEdb [29], a manually curated database that catalogs human cell–cell interactions across diverse physiological contexts at the cell-type level. Ligand–receptor protein–protein interaction (PPI) data were sourced from Cellinker [30], a comprehensive platform for intercellular communication analysis that documents over 3,700 human ligand–receptor pairs supported by literature. Finally, cell-type-specific protein expression profiles were retrieved from the Human Protein Atlas [31], a program that maps the human proteome in cells, tissues, and organs via an integration of antibody-based imaging, mass spectrometry-based proteomics, and transcriptomics.

### Calculate similarity score between different cell-cell interfaces

To systematically quantify the compositional similarity between different cell–cell interfaces, we employed the Jaccard Index [52]. This metric evaluates the overlap between two interfaces based on their sets of cell adhesion PPIs. For any two cell–cell interfaces, defined as Interface I and Interface J, the Jaccard Index was calculated as follows:

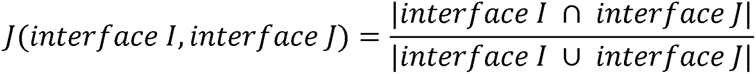

The numerator in above equation denotes the number of PPIs pairs shared between both interfaces, while the denominator denotes the total number of PPIs pairs present in either interface. The resulting index ranges from 0 to 1, where a score of 0 indicates disjoint interfaces with no shared molecular interactions (complete heterogeneity), and a score of 1 indicates identical adhesion profiles. This similarity matrix served as the quantitative basis for subsequent network clustering and community detection analyses.

The Jaccard index was selected to accommodate the binary interaction fingerprints, where each PPI is either retained or absent at a given cell-cell interface after expression filtering. This metric strictly evaluates observed, shared interactions while normalizing against the total number of interactions present in either interface. Crucially, this approach avoids the artificial inflation of similarity scores caused by shared absences in highly sparse vectors. Although the Sørensen–Dice coefficient [53] offers a valid alternative measure of overlap, it is a monotonic transformation of the Jaccard index; consequently, substituting one for the other preserves the rank order of pairwise similarities and the resulting network topology. On the other hand, we ruled out the Hamming distance [54], as it needs to define a complete binary vector across all theoretical PPIs. Given the sparse and incompletely mapped space of possible CAM-mediated interactions, the Hamming distance would be influenced by the size of the unobserved background.

### Cell-cell interface community detection

To translate pairwise comparisons into a global analytical framework, we utilized the calculated Jaccard similarity coefficients as the defining metric for network connectivity. We constructed an interface similarity network where each node represents a distinct cell–cell interface. The edges between nodes were weighted according to their Jaccard scores, such that interfaces with high molecular overlap were strongly connected, while those with divergent compositions remained unconnected. This transformation allowed us to represent the biological data as a topological map, where the proximity of two interfaces corresponds directly to the conservation of their adhesion protein repertoires.

We then applied the Clauset-Newman-Moore (CNM) algorithm [28] to this Jaccard-weighted network to identify higher-order structural organization. The CNM algorithm is a hierarchical clustering method that partitions the network into distinct “communities” by optimizing modularity, a value that measures the density of links within communities compared to links between them. By iteratively merging groups of interfaces that share strong Jaccard-based connections, the algorithm revealed the optimal partition of the network. The CNM algorithm is parameter-free, as it automatically determines the optimal number of communities by maximizing the modularity function, thereby avoiding subjective thresholds or pre-defined cluster counts.

We chose the CNM algorithm for our primary analysis because it is deterministic, parameter-free, and highly efficient for our 41-interface network, optimizing modularity without a pre-specified cluster count. Other methods are powerful alternatives that also maximize modularity, such as Louvain-based approaches [55]. However, they rely on heuristics that can produce non-identical partitions based on initialization or resolution settings. Rather than benchmarking community-detection algorithms, our goal was to achieve a strictly reproducible decomposition of a modestly sized, weighted similarity network. Importantly, because our pipeline ingests a standard similarity matrix and weighted graph, hierarchical clustering can be easily substituted in future sensitivity analyses. We expect key structural findings, such as highly conserved PPIs and recurrent motifs, to remain robust across algorithms, while the algorithmic sensitivity is primarily limited to weakly connected boundary interfaces.

### Structural modeling of PPIs

To investigate the molecular basis of the identified network motifs, we generated high-confidence 3D structural models for selected protein complexes using AlphaFold 3 [56]. AlphaFold 3 is a diffusion-based deep learning architecture capable of predicting the joint structure of multimers with high accuracy. From these structural models, we defined the binding interfaces by extracting all residues containing at least one side-chain atom within a distance of 3.0 Å from any atom of the interacting partner. To assess potential regulatory mechanisms such as steric competition, we calculated the interface overlap between different PPIs sharing a common protein component. By comparing the sets of interface residues involved in each interaction, we determined whether distinct partners compete for the same structural surface or bind to distinct, non-overlapping sites. Finally, the thermodynamic stability of these interactions was quantified using PRODIGY [51]. PRODIGY is a structure-based computational method that predicts binding affinity and dissociation constants by analyzing the number of interfacial contacts (ICs) and the physicochemical properties of the non-interacting surface (NIS).

### Code availability

All relevant source codes of the CNM classification and Interface Calculation can be found in the GitHub repository: https://github.com/wujah/InterCellDB.

## Acknowledgement

This work was supported by the National Institutes of Health under Grant Numbers R01GM162824, and the United States – Israel Binational Science Foundation Project Number: 2023336. This work is also support from the Rose F. Kennedy Intellectual and Developmental Disabilities Research Center (P50 HD105352) through a pilot award and the Einstein 2030 Seed Fund. This work is also partially supported by a start-up grant from Albert Einstein College of Medicine. Computational support was provided by Albert Einstein College of Medicine High Performance Computing Center.

## Author Contributions

Z.S and Y.W. designed research; Z.S. and Y.W. performed research; Z.S., D. J. and Y.W. analyzed data; D.J. and Y.W. wrote the paper.

